# Glycemia regulates circadian rhythms in behavior and transcriptional output in mice

**DOI:** 10.64898/2026.12.09.771903

**Authors:** Rasmus H. Reeh, Daniel C. Levine, Thomas McMahon, Lærke Poulsen Larsen, Loic Metz, Gayle R. S. Gajadin, Per Hägglund, Ying-Hui Fu, Thomas Mandrup-Poulsen, Louis J. Ptáček

## Abstract

The circadian clock coordinates oscillatory gene transcription and metabolism with metabolic cues that repeat each day. The substrate signals that impact clock function in the diabetic state have not been defined. We hypothesized that hyperglycemia drives circadian mistiming under diabetic conditions. Diabetic *Akita* mice had advanced behavioral phase and shortened period that was rescued by lowering glucose by both dietary and pharmacological means. High glucose increased phosphorylation of the core clock protein PERIOD2 *in vitro* at sites linked to period shortening. Hyperglycemia also altered core clock transcriptional rhythms and reprogrammed genome-wide clock gene expression in liver. Hyperglycemia-associated hepatic transcriptional reprogramming was consistent with genetic clock disruption and nominated peroxisome proliferator-activated receptor (PPAR) as a candidate proximal regulator. Together, these findings identify hyperglycemia as a modifiable clock-timing signal and suggest that glycemic correction may intercept a feed-forward cycle linking hyperglycemia and circadian disruption to progressive deterioration of the diabetic state.

## Introduction

The circadian clock aligns physiology with the 24-h day, enabling organisms to anticipate recurrent environmental patterns. The molecular core clock is an interlocked transcriptional-translational feedback loop in which the CLOCK/BMAL1 heterodimer activates transcription of clock-controlled genes, including those that encode its own repressors, the PERIOD (PER) and CRYPTOCHROME (CRY) proteins [1]. This temporal organization coordinates daily physiology, including behavioral activity, body temperature, endocrine signaling, and tissue-specific metabolism [2, 3].

The circadian clock is intimately linked with metabolic state. Genetic abrogation of the clock in mice causes obesity and diabetes [4], and circadian misalignment, as imposed by shift work, impairs metabolic homeostasis and increases cardiometabolic disease risk [5, 6]. Conversely, nutritional interventions such as high-fat diet or caloric restriction affect periodicity of the circadian clock [7], sleep/wake patterns [7, 8], adaptation to seasonal light cycles [9], and the genome-wide transcriptional output of the clock [10, 11]. Notably, temporal alignment of nutrient intake with the circadian cycle through time-restricted feeding paradigms that minimize circadian disruption prevents diet-induced obesity from high-fat diet [12–14] and extends lifespan more than traditional caloric restriction [15]. These observations suggest that disruption of the clock is a necessary feature of nutrient-dependent dysmetabolism, yet a gap remains in our understanding of the precise substrate signals that mediate metabolic feedback to the clock. Identification of these signals is critical for interception of the vicious cycle between metabolic disease and circadian mistiming.

Here, we hypothesized that hyperglycemia is a key component of circadian mistiming observed under diabetic conditions *in vivo* and *ex vivo*. We report that glucose concentration affects behavioral activity and circadian period *in vivo*, phosphorylation of PER2 *in vitro*, liver PER2 reporter rhythms *ex vivo*, and hepatic core clock gene expression *in vivo*. Hepatic transcriptional reprogramming by hyperglycemia *in vivo* overlapped with gene expression signatures induced by genetic clock disruption and nominated PPAR pathways as mechanism.

## Results

### Glucose-lowering interventions reverse phase-advanced behavioral activity in hyperglycemic *Akita* mice

By 24-h blood glucose profiling, we first confirmed that *Akita* (AK) mice were hyperglycemic when fed chow *ad libitum* **(Figure 1A-B)** and had low C-peptide levels (**Figure S1A**). To test whether the diabetic state in *Akita* mice alters circadian phase *in vivo*, we compared video-tracked locomotor activity in *Akita* mice to that in WT controls, with both groups maintained under a 12-h light/12-h dark cycle (light-dark, LD) and *ad libitum* feeding. Diabetic *Akita* mice showed increased video-tracked activity in the two hours prior to the start of the dark period (ZT10-12) compared to WT controls, consistent with a circadian phase advance causing an earlier onset of nocturnal activity (**Figure 1C-D and S1B**).

**Figure 1:**
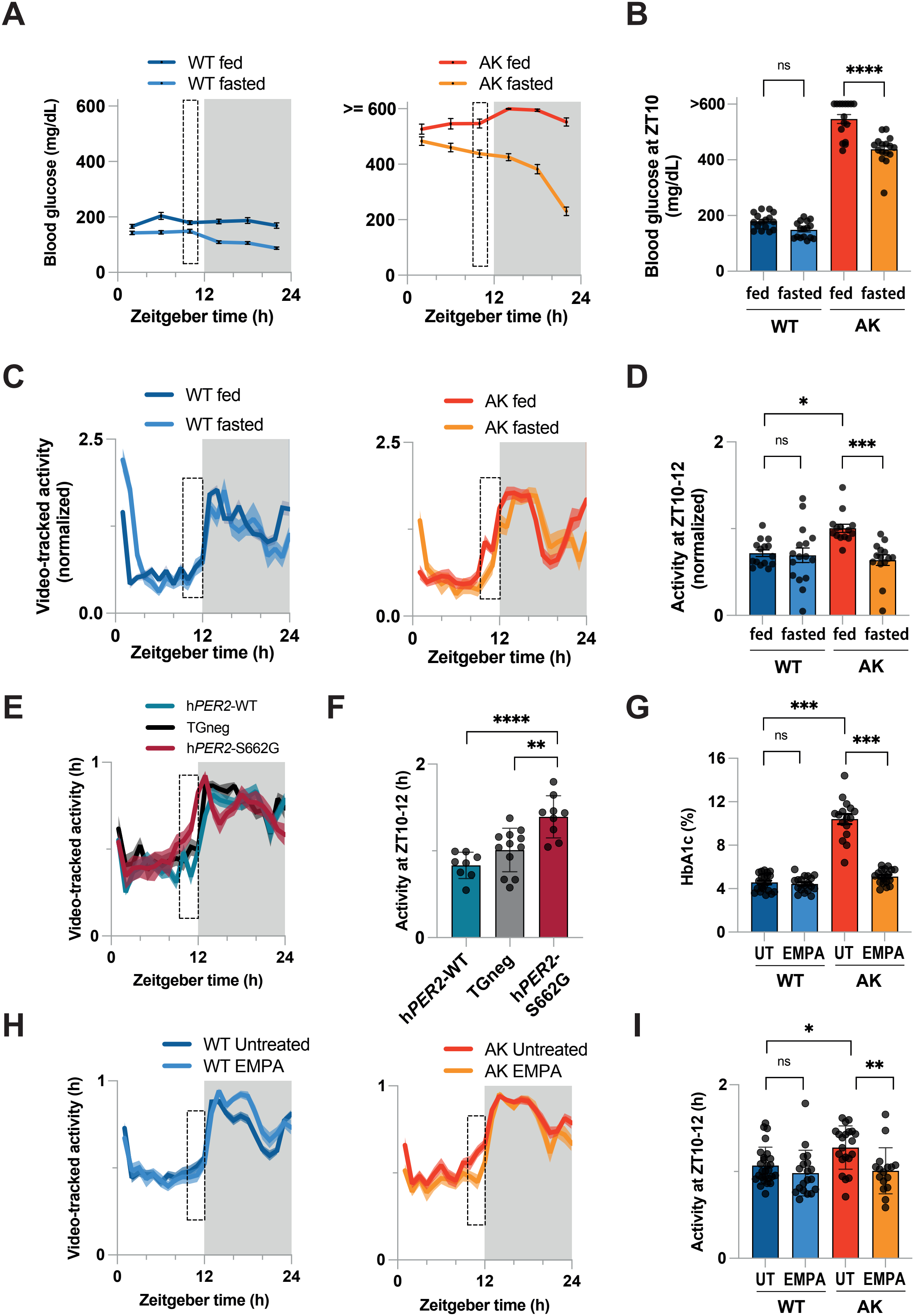
Glucose-lowering interventions reverse phase-advanced behavioral activity in diabetic *Akita* mice. **A, B,** Tail-vein blood glucose profiles across the 12-h light/12-h dark cycle (**A**) and blood glucose at ZT10 (**B**) in WT and diabetic *Akita* (AK) mice under *ad libitum*-fed and fasted conditions. Food was removed at ZT0, coinciding with lights-on; ZT12 denotes lights-off. WT, n = 15; AK, n = 14. **C, D,** Video-tracked locomotor activity across the light-dark cycle (**C**) and during the prespecified ZT10-12 phase-advance window (**D**) in fed and fasted WT and AK mice, normalized at each time point to that mouse’s 24-h mean. WT, n = 15; AK, n = 14; one fed WT recording is unavailable owing to technical video-tracking failure. **E, F,** Video-tracked locomotor activity across the light-dark cycle (**E**) and during ZT10-12 (**F**) in h*PER2*-WT, transgene-negative (TGneg), and h*PER2*-S662G mice. h*PER2*-WT, n = 8; transgene-negative, n = 12; h*PER2*-S662G, n = 9. **G,** Glycated hemoglobin (HbA1c) in untreated (UT) and empagliflozin-treated (EMPA) WT and AK mice. WT UT, n = 21; WT EMPA, n = 18; AK UT, n = 16; AK EMPA, n = 18. **H, I,** Video-tracked locomotor activity across the light-dark cycle (**H**) and during ZT10-12 (**I**) in UT and EMPA-treated WT and AK mice. WT UT, n = 27; WT EMPA, n = 19; AK UT, n = 21; AK EMPA, n = 16. Data are presented as mean ± SEM. Statistical significance was assessed as follows: blood glucose at ZT10 (**B**) and HbA1c (**G**) were analyzed by two-way ANOVA followed by Šídák’s multiple comparisons test; video-tracked activity during ZT10-12 (**D, F, I**) was analyzed by two-way repeated-measures ANOVA, followed by Šídák’s multiple comparisons test. ns, not significant; \**P* < 0.05; \*\**P* < 0.01; \*\*\**P* < 0.001; \*\*\*\**P* < 0.0001.

To estimate the effect size of the phase advance in diabetic *Akita* mice, we compared it to that observed in transgenic h*PER2*-S662G mice, a model of Familial Advanced Sleep Phase (FASP) known to exhibit phase-advanced circadian rhythms [16, 17]. Using the same video-tracking protocol, h*PER2*-S662G mice had increased ZT10-12 activity relative to h*PER2*-WT and transgene-negative controls, mirroring the direction of the phase advance observed in diabetic *Akita* mice, albeit with a larger effect size (**Figure 1E-F**).

We next asked if lowering glycemia affected the phase advance in diabetic *Akita* mice. We first chose to decrease blood glucose in the mice by subjecting them to a continuous fast from the start of the light period (ZT0). Fasting lowered blood glucose in both WT and diabetic *Akita* mice across the entire circadian cycle (**Figure 1A-B**), but most markedly so in *Akita* mice, where 22 h of fasting lowered glycemia to levels similar to those of WT *ad libitum*-fed mice. At ZT10, the time that coincides with the start of the phase advance in diabetic *Akita* mice, blood glucose was lowered by 108 mg/dL in fasted compared to fed *Akita* mice, with no significant effect in WT mice (**Figure 1A-B**). Remarkably, the increased activity of diabetic *Akita* mice at ZT10-12 was also normalized by fasting (**Figure 1C-D**). Upon refeeding, the phase advance at ZT10-12 recurred in diabetic *Akita* mice (**Figure S1B**).

The rise in body temperature in anticipation of the transition from the resting to the active phase is a circadian clock-regulated physiological output [18]. We therefore assessed 24-h body temperature profiles of WT and diabetic *Akita* mice under the same fed and fasted conditions as above. We quantified the rate of temperature increase during ZT10-12 rather than absolute temperature to normalize for differences in thermogenic setpoint (**Figure S1C**) and to assess the shift in body temperature rhythms that are relevant for the rest-to-active transition. A faster increase in ZT10-12 body temperature was observed in diabetic *Akita* mice than in WT mice (**Figure S1D)**, consistent with the phase advance in locomotor activity in the diabetic state. Fasting significantly slowed the rate at which body temperature increased during ZT10-12 in *Akita* but not in WT mice, suggesting that blood glucose also regulates this key circadian output.

To isolate glycemia as a causative factor from other dysmetabolic conditions inherent to the diabetic state that might be reversed by a multifactorial metabolic intervention such as fasting, we treated *Akita* and WT mice with the glucose-lowering sodium-glucose cotransporter 2 inhibitor empagliflozin (EMPA). Long-term glycemic exposure was assessed by glycated hemoglobin (HbA1c). Consistent with previous studies [19], *Akita* mice had 2.3-fold higher HbA1c than WT controls (10.4% vs. 4.6%; **Figure 1G**). EMPA normalized HbA1c in *Akita* mice and had no effect in WT mice (**Figure 1G**). While untreated *Akita* mice demonstrated a phase advance during ZT10-12 relative to WT mice as observed above, EMPA normalized the circadian phase of behavior observed in diabetic *Akita* mice, while having no effect in WT mice (**Figure 1H-I**).

Thus, hyperglycemia in diabetic *Akita* mice caused a phase advance of clock-controlled behavioral and physiological outputs under light-dark conditions.

### Pharmacological correction of hyperglycemia reverses shortened free-running period in *Akita* mice

To determine whether the phase-advanced locomotor activity and faster rise in body temperature observed under entrained light-dark conditions reflected altered endogenous circadian timing, we measured *ad libitum* wheel-running activity in constant darkness, a readout of the function of the endogenous circadian pacemaker in the suprachiasmatic nucleus of the hypothalamus. Mice were first entrained to a 12-h light/12-h dark cycle and then released into constant darkness, where period was determined from the interval between the daily onsets of wheel-running activity recorded over 10 days (**Figure 2A-B**). Untreated *Akita* mice displayed a shorter free-running period than WT controls, with a mean difference of 9 min (SE 2 min, P = 0.0049; **Figure 2B**). EMPA treatment reversed this period shortening in *Akita* mice, normalizing the free-running period of EMPA-treated *Akita* mice to levels similar to those in WT mice.

**Figure 2:**
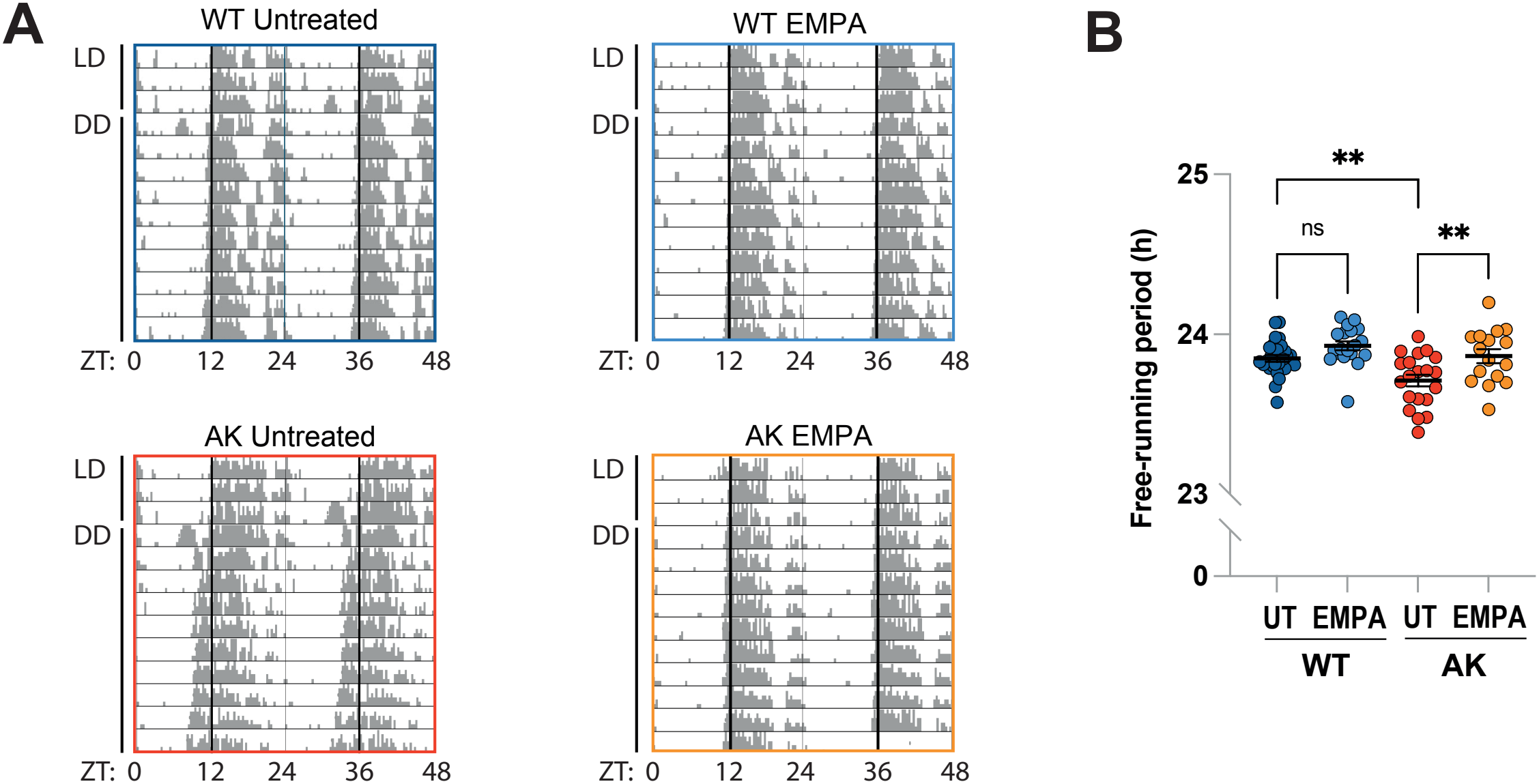
Pharmacological correction of hyperglycemia reverses shortened free-running period in diabetic *Akita* mice. **A,** Representative wheel-running actograms from untreated (UT) and empagliflozin-treated (EMPA) WT and diabetic *Akita* (AK) mice. Mice were first entrained to a 12-h light/12-h dark cycle (LD) and then released into constant darkness (DD). **B,** Quantification of free-running period in DD, calculated from daily wheel-running activity onsets beginning on day 4 after release into DD. WT UT, n = 27; WT EMPA, n = 19; AK UT, n = 20; AK EMPA, n = 16. Data are presented as mean ± SEM. Statistical significance was assessed by two-way ANOVA followed by Šídák’s multiple comparisons test. ns, not significant; \*\**P* < 0.01.

In summary, long-term hyperglycemia causes a shortened endogenous circadian period.

### High glucose increases phosphorylation of PER2 degron regions *in vitro*

PER2 phosphorylation regulates circadian period through a ‘phosphoswitch’ that balances stabilizing phosphorylation events in the FASP region, prolonging PER2 repressor activity and extending circadian period, against destabilizing phosphorylation events at PER2 degron sites, promoting PER2 degradation and shortening circadian period [16, 17, 20]. Given that glycemia changed circadian timing *in vivo*, we next asked whether glucose alters PER2 phosphorylation. We focused on three phosphorylated regions of PER2 implicated in stability and period regulation: the FASP region containing S659, S662, S665, S668, and S671 [16, 17, 20]; the canonical β-transducin repeat-containing protein (β-TrCP) degron region containing S478/S482 [21]; and an N-terminal degron region containing S93 [22].

To map PER2 phosphorylation across these regulatory regions and determine whether they were glucose-responsive, we expressed mouse PER2 in HEK293 cells cultured at low (5 mM) and high (25 mM) glucose concentrations for 48 h and quantified PER2 phosphopeptides by mass spectrometry (MS). We could detect the phosphorylation at S662 in the FASP region, at S482 in the canonical degron region, and at S93 in the alternate/N-terminal degron region (**Figure 3A-C**), as well as additional phosphorylation events within amino acid residues 81-111 (**Figure S2**). For each regulatory region, we calculated a phosphorylation ratio by dividing the summed MS1 intensities of detected phosphopeptides by the summed MS1 intensities of detected non-phosphorylated peptides spanning the corresponding region. High media glucose increased *in vitro* PER2 phosphorylation in both the canonical and alternate degron regions (**Figure 3D-E**), a pattern consistent with a shorter circadian period. By contrast, FASP-region phosphorylation ratios were low and were not significantly altered by glucose concentration (**Figure 3F**).

**Figure 3:**
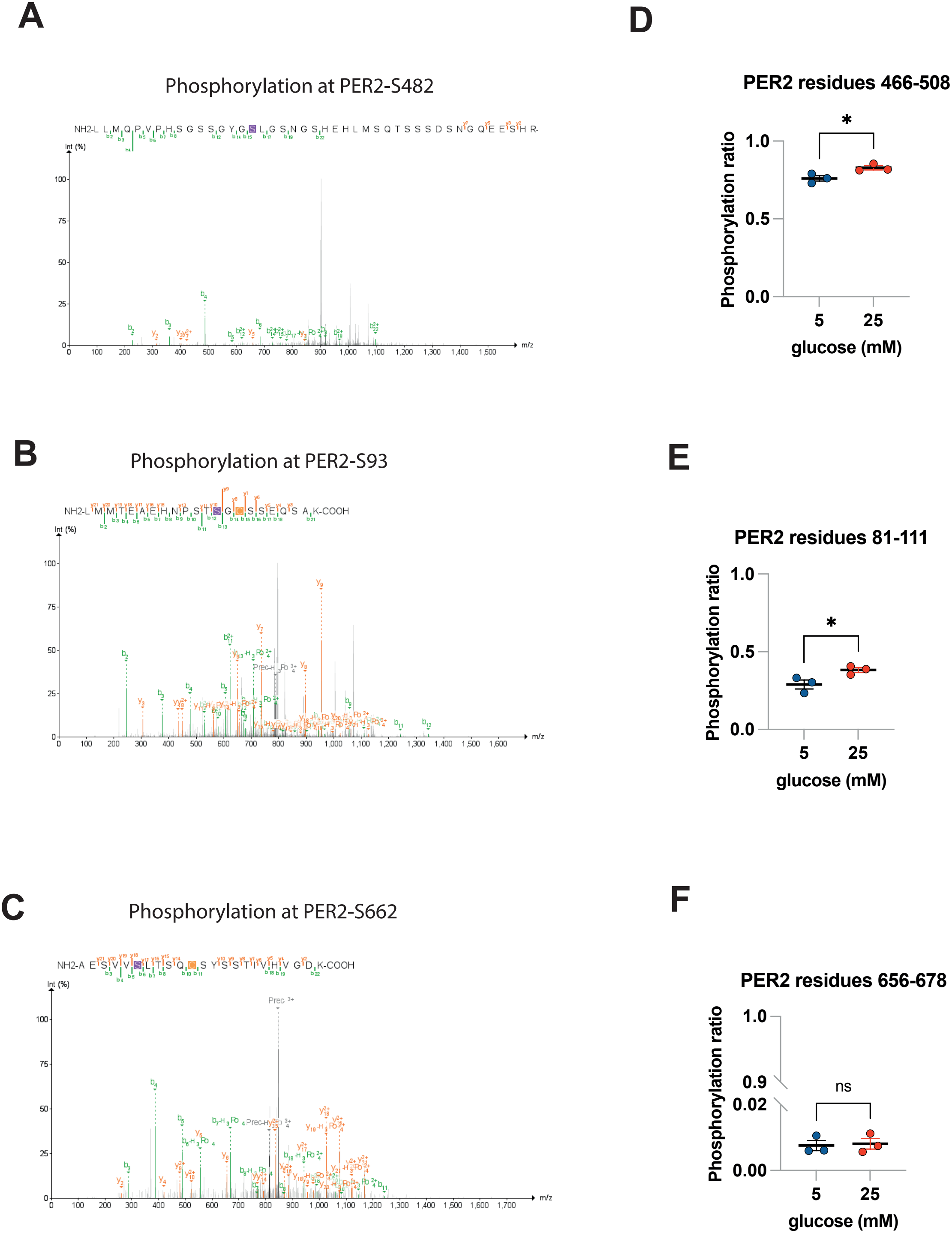
High glucose increases phosphorylation of PER2 degron regions *in vitro*. **A-C,** Representative annotated LC-MS/MS spectra of mPER2 phosphopeptides detected in HEK293 cells transiently expressing mPER2 after 48 h culture in 5 or 25 mM glucose. Spectra show phosphorylation in the canonical β-TrCP degron region at S482 **(A)**, the N-terminal degron region at S93 **(B)**, and the familial advanced sleep phase (FASP) region at S662 **(C)**. The peptide sequence above each spectrum shows the detected phosphopeptide, with the highlighted serine (S) indicating the assigned phosphorylation site and highlighted cysteine (C) indicating carbamidomethylation site. Assigned b- and y-ions are shown in green and orange, respectively. Int (%), relative fragment-ion intensity normalized to the base peak; m/z, mass-to-charge ratio; -H_3_PO_4_, neutral loss of phosphoric acid; Prec., precursor ion. **D-F,** Region-level phosphorylation ratios for the canonical β-TrCP degron region **(D)**, the N-terminal PER2 region spanning residues 81-111 **(E)**, and the FASP region **(F)**. Phosphorylation ratios were calculated as the summed MS1 intensity of detected phosphopeptides mapping to each region divided by the summed MS1 intensity of the corresponding non-phosphorylated peptides for that region. n = 3 technical replicates per glucose condition. Data are presented as mean ± SEM. Statistical significance was assessed by unpaired two-sided t-tests.

Together, these data indicate that PER2 degradation motifs may be candidate glucose-sensitive regulatory sites within the molecular clock and provide a mechanism consistent with the shortened period behavioral timing observed in hyperglycemic *Akita* mice *in vivo*.

### PER2 rhythmicity is altered in liver but not lung explants from diabetic *Akita* mice

To assess whether glycemia affects real-time clock oscillator function in liver and a peripheral comparator tissue, we crossed the PER2::LUC reporter allele onto *Akita* and WT mice. Fresh explants of liver, a major regulator of systemic glucose homeostasis [23], and lung, a peripheral comparator tissue, from untreated and EMPA-treated *Akita*- and WT-PER2::LUC mice were cultured under identical *ex vivo* conditions, and PER2::LUC bioluminescence was recorded every 10 minutes for 6.5 days to quantify rhythmic parameters (**Figure 4** and **Figure S3**).

**Figure 4:**
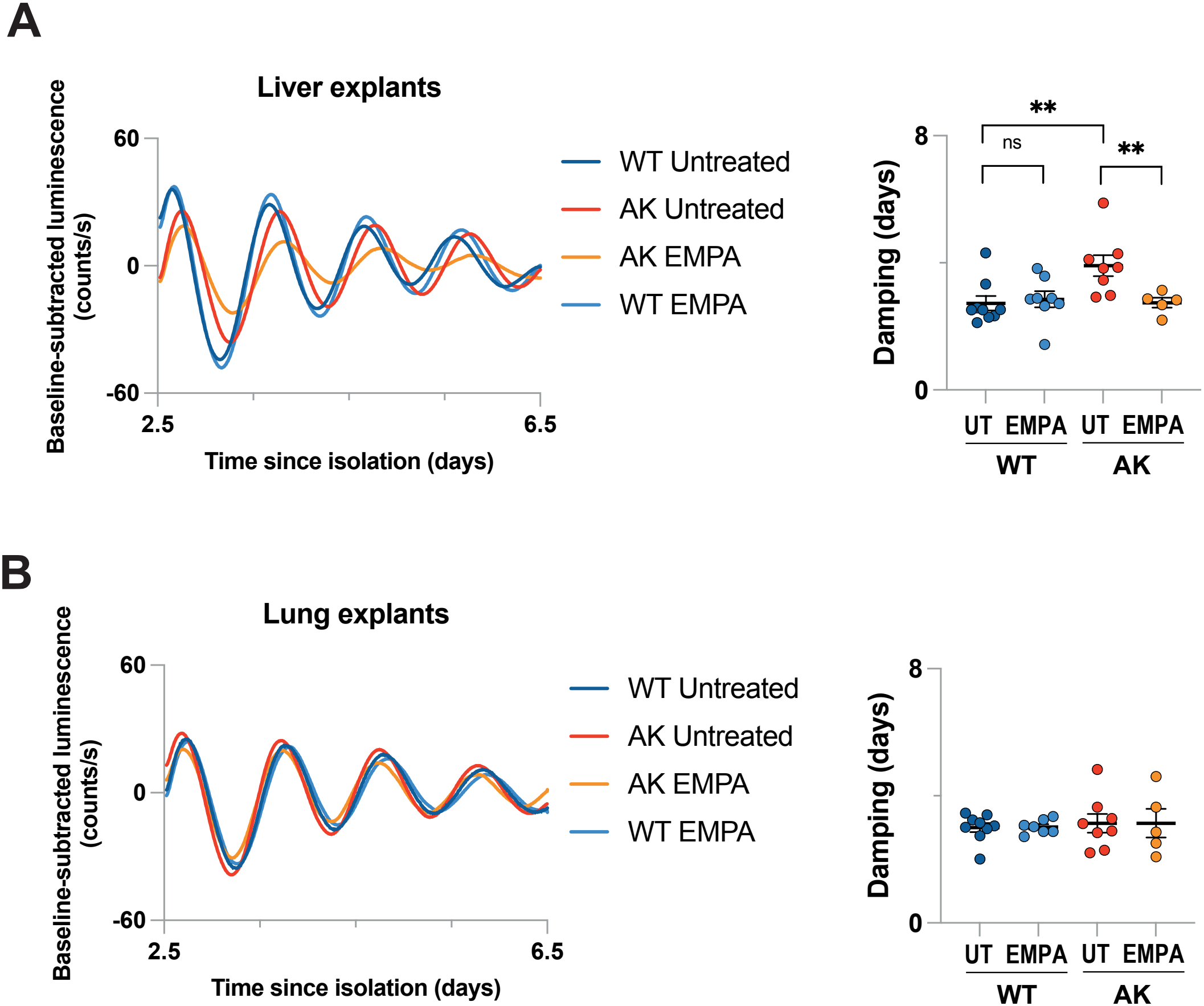
PER2 rhythmicity is altered in liver but not lung explants from diabetic *Akita* mice. **A, B,** Representative detrended PER2::LUC bioluminescence traces and quantification of damping time in liver (**A**) and lung (**B**) explants from untreated (UT) and empagliflozin-treated (EMPA) WT and diabetic *Akita* (AK) mice. Explants were collected at ZT17-18 and recorded *ex vivo* for 6.5 days in medium containing 25 mM glucose. Rhythmic parameters were extracted from days 2.5-6.5 after culture initiation. Damping time was defined as the time required for the fitted rhythm amplitude to decay to 37% of its initial value. Data are presented as mean ± SEM. For liver explants, WT UT, n = 9; WT EMPA, n = 8; AK UT, n = 8; AK EMPA, n = 5. For lung explants, WT UT, n = 9; WT EMPA, n = 7; AK UT, n = 8; AK EMPA, n = 5. Statistical significance was assessed by two-way ANOVA, followed by Šídák’s multiple comparisons test. ns, not significant; \*\**P* < 0.01.

Damping time (defined as the time required for an oscillation to decay to 37% of its initial amplitude) was 1.1 days longer in liver explants from untreated *Akita* mice than from EMPA-treated *Akita* mice and WT controls, suggesting that rhythm persistence was sensitive to prior glycemic correction (**Figure 4A**). Liver explants from untreated diabetic mice displayed a phase advance of 2.1 h, consistent with the phase advance in locomotor behavior and body temperature that we observed *in vivo*, and a 33% decrease in amplitude compared to WT controls (**Figure S3A**). These phase and amplitude changes persisted despite EMPA treatment, suggesting that dysmetabolic characteristics of diabetes other than glycemia also affect peripheral circadian clocks. Liver explant period did not differ between *Akita* and WT mice (**Figure S3A**). Lung explants showed no detectable differences in any of the rhythmic parameters (**Figure S3B**).

Together, these data indicate that *Akita* mice exhibit altered liver, but not lung, PER2::LUC oscillations, with damping time being sensitive to prior correction of hyperglycemia.

### Hyperglycemia is associated with coordinated core clock gene changes in diabetic *Akita* liver

Given the altered PER2 rhythmicity in liver explants from diabetic *Akita* mice, part of which was glucose-dependent, we next asked whether hyperglycemia was associated with changes in the liver core clock gene expression. We performed mRNA-seq of liver from untreated and EMPA-treated *Akita* and WT mice sampled at ZT11, coinciding with the phase advance onset of activity, and analyzed a predefined core clock gene set comprising activators (*Bmal1, Clock, Npas2, Rora, Rorb, and Rorc)* and repressors (*Per1, Per2, Per3, Cry1, Cry2, Nr1d1 (RevErbα),* and *Nr1d2 (RevErbβ))*. Ranked gene-set analysis showed that core clock genes were preferentially shifted towards higher expression in untreated hyperglycemic *Akita* liver relative to EMPA-corrected *Akita* liver, whereas no corresponding effect was observed in WT liver, in which EMPA did not alter glycemia (**Figure 5A**). This suggests that glycemia regulates the transcriptional network of hepatic core clock genes, consistent with our observations in liver tissue using the PER2::LUC reporter.

**Figure 5:**
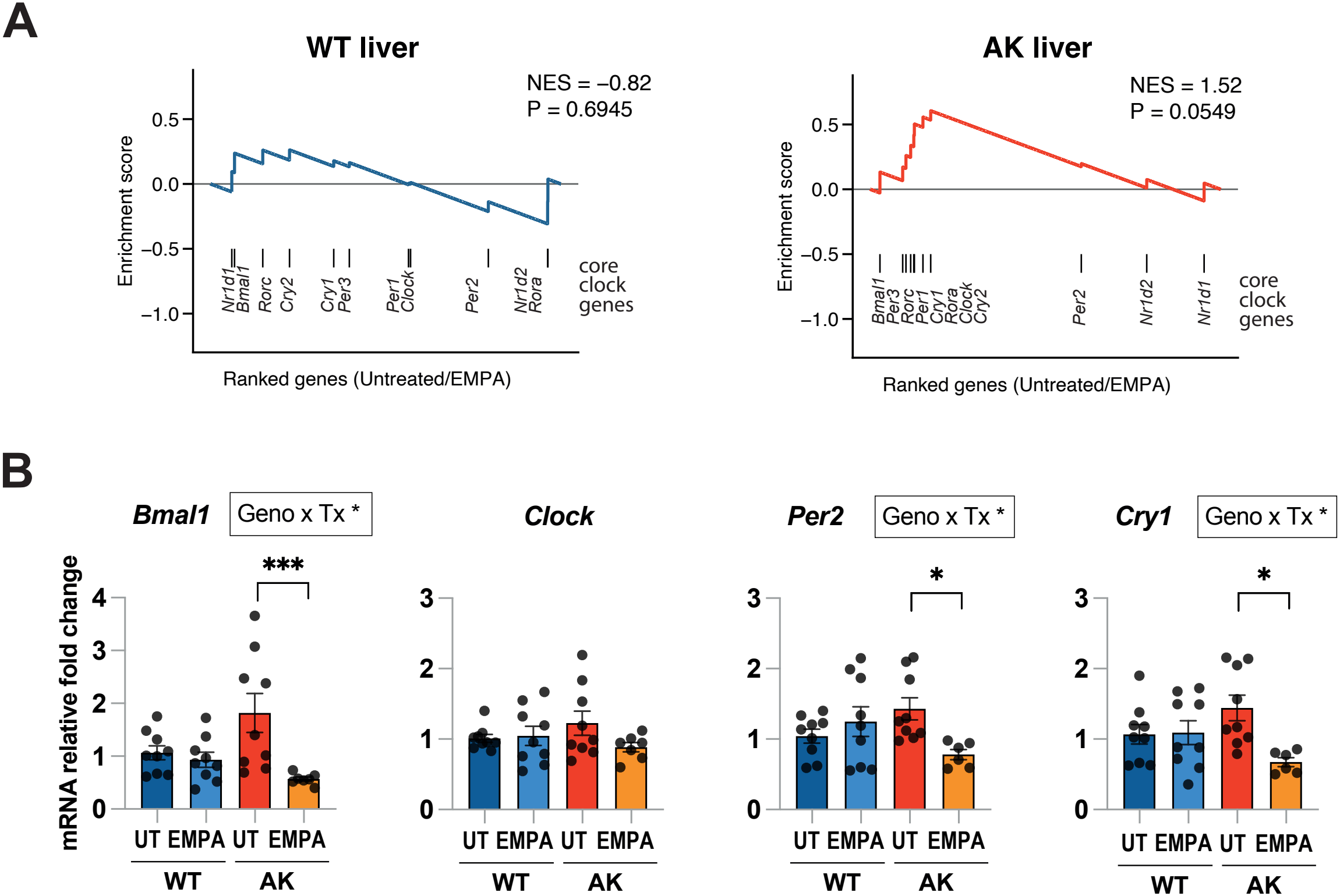
Hyperglycemia is associated with coordinated core clock gene changes in diabetic *Akita* liver. **A,** Gene-set enrichment analysis of a predefined core clock gene-set in WT and *Akita* (AK) liver from the untreated (UT) versus empagliflozin-treated (EMPA) comparison, ranked by DESeq2 statistics. NES, normalized enrichment score. **B,** RT-qPCR validation of selected core clock transcripts in liver from UT and EMPA-treated WT and AK mice collected at ZT11. Relative mRNA expression was calculated by the 2^−ΔΔCt^ method using *Hprt* and *Ppia* as reference genes. Data are presented as mean ± SEM. WT UT, n = 9; WT EMPA, n = 9; AK UT, n = 9; AK EMPA, n = 7. For **A**, statistical significance was assessed by fgseaMultilevel. For **B**, statistical significance was assessed by two-way ANOVA with genotype × treatment interaction (Geno x Tx), followed by Šídák’s multiple comparisons test. ns, not significant; \**P* < 0.05; \*\*\**P* < 0.001.

To validate these transcriptomic findings, we performed RT-qPCR for selected core clock genes, including the main activators (*Bmal1* and *Clock*) and repressors (*Per2* and *Cry1*). Although individual core clock genes showed modest expression changes by RNA-seq, RT-qPCR confirmed glycemia-associated changes in core clock gene expression in *Akita* liver consistent with the RNA-seq gene-set analysis, with significant differences detected by genotype-by-treatment interaction, driven by increased gene expression of *Bmal1, Per2*, and *Cry1* in untreated compared to EMPA-treated *Akita* mice (**Figure 5B**). In contrast, EMPA treatment had no effect on these transcripts in liver from WT controls.

Together, these findings indicate that hyperglycemia in diabetic *Akita* mice is associated with coordinated changes in hepatic core clock gene expression, linking the altered PER2 rhythmicity observed in liver explants and PER2 phosphorylation *in vitro* to changes in expression of core clock genes *in vivo*.

### Hyperglycemia-associated hepatic transcriptional remodeling intersects with the transcriptome of circadian disruption and suggests involvement of PPAR-linked programs

Having identified glycemia-driven control of core clock gene expression, we next interrogated whether the hyperglycemia-associated liver transcriptome intersected with transcriptional reprogramming induced by liver clock disruption. Using the same liver mRNA-seq dataset as above, we sought to tease apart the *Akita*-specific transcriptional response to EMPA from glucose-independent EMPA effects observed in WT mice, in which glycemia was unaffected. In *Akita* liver, 404 genes were significantly differentially expressed (“DE”) between untreated and EMPA-treated mice, compared with 210 genes that were differentially expressed by EMPA relative to untreated in WT liver (DESeq2, FDR-adjusted p-value < 0.05). Only 17 genes were differentially expressed in both *Akita* and WT liver by EMPA relative to untreated (**Figure 6A-B**). The remaining 387 *Akita*-specific genes were therefore defined as the hyperglycemia-associated transcriptional signature of the liver.

**Figure 6:**
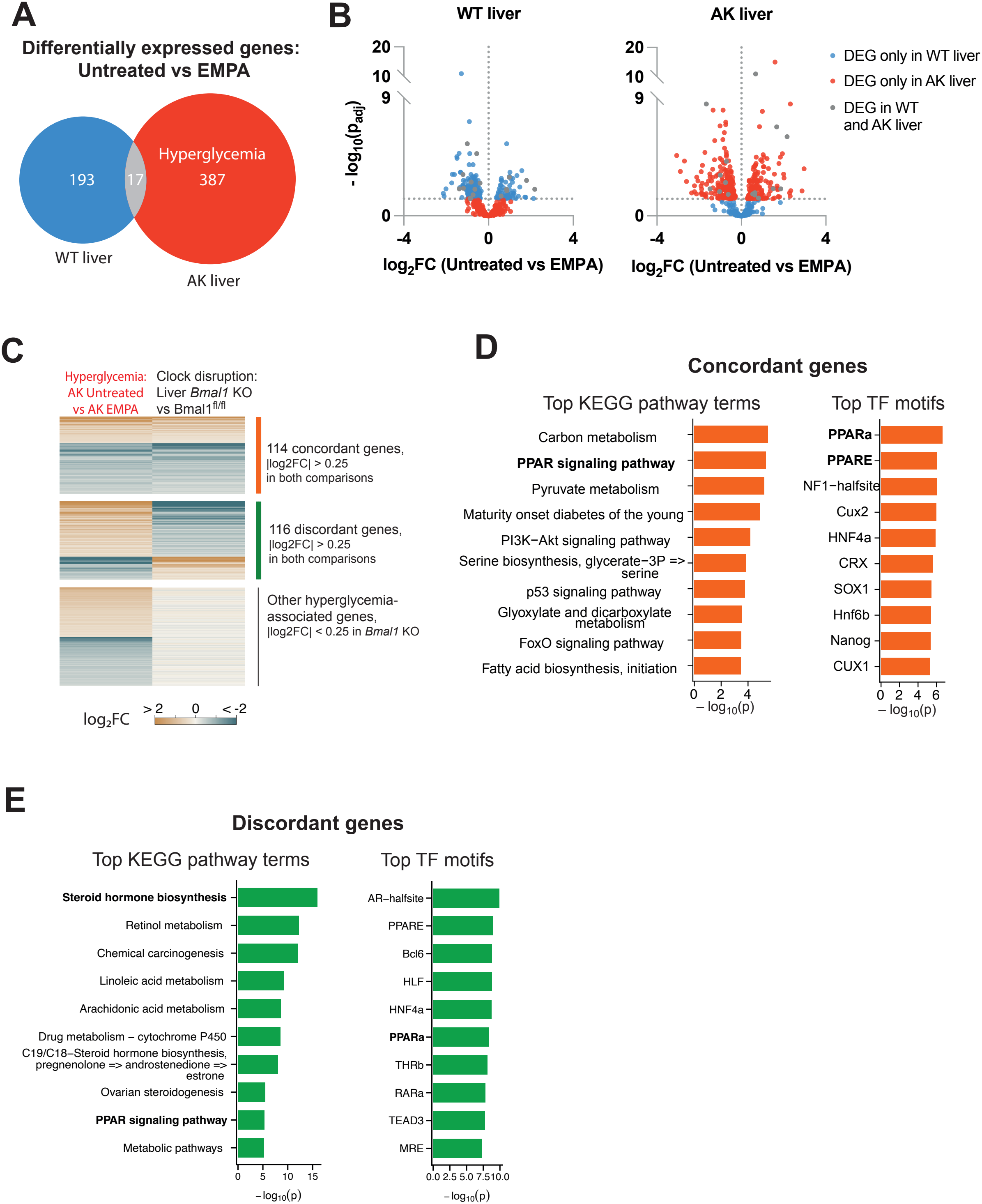
Hyperglycemia-associated hepatic transcriptional remodeling intersects with clock-disruption signatures and PPAR-linked programs. **A,** Overlap of differentially expressed genes in liver from the untreated (UT) versus empagliflozin-treated (EMPA) comparison in diabetic *Akita* (AK) and WT mice. Genes responsive to EMPA only in AK liver were defined as the hyperglycemia-associated gene set. **B,** Volcano plots showing liver gene expression changes in WT and AK liver in the UT versus EMPA comparison. The same genes are shown in both panels; colors indicate where each gene was differentially expressed: blue, WT only; red, AK only; gray, both WT and AK. The horizontal dotted line indicates adjusted P = 0.05, and the vertical dotted line indicates log_2_FC = 0. log_2_FC, log_2_ fold change. **C,** Heatmap comparing log_2_FC values for hyperglycemia-associated genes in AK liver (UT versus EMPA) with the corresponding log2FC values from publicly available liver-specific *Bmal1* knockout versus *Bmal1*^fl/fl^ control liver RNA-seq data (GEO: GSE284601). Genes were classified as concordant, discordant, or other hyperglycemia-associated genes. Concordant and discordant genes changed in the same or opposite direction, respectively, with |log_2_FC| > 0.25 in both comparisons. Other hyperglycemia-associated genes did not meet this threshold in one or both comparisons. **D, E,** Top enriched KEGG pathway terms and transcription factor (TF) motifs among concordant (**D**) and discordant genes (**E**). Bars show -log_10_ nominal P values. DEGs were identified using DESeq2 with Benjamini-Hochberg-adjusted *P* < 0.05. KEGG pathway enrichment and transcription factor motif enrichment were performed using HOMER. AK UT, n = 5; AK EMPA, n = 5; WT UT, n = 5; WT EMPA, n = 5.

We next examined whether the hyperglycemia-associated transcriptome resembled the transcriptional reprogramming caused by hepatic clock disruption. We compared the 387 *Akita*-specific differentially expressed genes with publicly available liver-specific *Bmal1* knockout (KO) RNA-seq data (GEO: GSE284601) [24]. To compare the direction of transcriptional change, we used untreated *Akita* versus EMPA-treated *Akita* liver as the hyperglycemic reference contrast. Thus, positive log_2_ fold changes reflect higher expression in the hyperglycemic state. Genes were classified as concordant or discordant according to whether their log_2_ fold-change directions matched or opposed those observed in liver-specific *Bmal1* knockout versus *Bmal1^fl/fl^* control liver. This analysis identified 114 concordant and 116 discordant genes (**Figure 6C**), indicating that hyperglycemia-associated remodeling partly aligns with hepatic clock disruption, while a similarly sized component shows opposing transcriptional changes.

Pathway and motif analyses identified metabolic nuclear receptor signatures within these gene sets. Concordant genes were enriched for metabolic pathways including carbon metabolism, PPAR signaling, pyruvate metabolism, and PI3K-Akt signaling, while their linked regulatory regions were enriched in PPARα and PPARE motifs (**Figure 6D**). Discordant genes highlighted a related lipid and hormone metabolic axis, with enrichment for steroid hormone biosynthesis, retinol metabolism, fatty acid-derived pathways, and cytochrome P450-associated drug metabolism, accompanied by nuclear receptor-associated motifs including AR-halfsite, PPARE, PPARα, RARα, and THR (**Figure 6E**).

Given the enrichment of PPAR signaling and PPAR-related motifs, we next asked whether the overlap in transcriptional signatures between hyperglycemia and hepatic *Bmal1* KO contained genes responsive to PPARα perturbation. We analyzed a publicly available liver RNA-seq dataset from *Ppara* null mice (GEO SuperSeries: GSE118789) [25] and projected PPARα-regulated genes onto the hyperglycemia-*Bmal1* KO comparison as above. Genes responsive to PPARα perturbation were present among both concordant and discordant genes (**Figure S4A**), indicating that the hepatic clock-associated transcriptional response to hyperglycemia includes a PPARα-sensitive hepatic gene program.

Together, these analyses show that hyperglycemia-associated remodeling of the liver transcriptome intersects with transcriptional signatures of clock disruption, involving metabolic nuclear receptor programs known to link peripheral circadian clocks with metabolic outputs [26]. Steroid and lipid metabolic pathway signatures were prominent, and the combination of pathway enrichment, regulatory motif enrichment, and genes responsive to PPARα perturbation nominates PPAR-linked signaling as a candidate axis connecting glycemic state to hepatic circadian clock dysfunction.

## Discussion

This study identifies hyperglycemia as a key driver of circadian mistiming under diabetic conditions *in vivo* and *ex vivo*. Thus, in hyperglycemic *Akita* mice, acute glucose lowering by fasting and long-term glycemic correction with an inhibitor of the sodium-glucose cotransporter 2, empagliflozin, reversed phase-advanced behavioral activity under light-dark conditions. Empagliflozin also normalized the shortened free-running period in constant darkness, demonstrating that glycemic correction resets endogenous circadian timing. At the molecular and tissue levels, high glucose increased phosphorylation of PER2 degron regions *in vitro*, and hyperglycemia *in vivo* was associated with altered liver clock oscillation, coordinated changes in hepatic core clock gene expression and transcriptional remodeling that intersected with liver clock disruption signatures, nominating PPAR-linked nuclear receptor signaling as a candidate mechanistic link.

Prior metabolic disease models have not isolated glycemia as the causative factor underlying dysmetabolic circadian perturbation. Although diabetic *db/db* mice show disrupted diurnal activity, body temperature, and blood pressure rhythms, sleep fragmentation, and shifted or dampened molecular rhythms in liver and other tissues [27–30], this phenotype is confounded by severe obesity, insulin resistance, and deficient leptin receptor signaling. Similar reservations pertain to high-fat diet models having altered feeding and activity patterns, lengthened free-running period, and advanced liver clock rhythms, with partial reversibility after dietary correction [7, 31, 32]. Besides obesity, insulin resistance and altered leptin signaling, low-grade inflammation and altered insulin action confound the identification of causative factors underlying circadian perturbation in these models. Altered insulin action may be particularly relevant because insulin-induced PERIOD protein synthesis can entrain circadian rhythms [33]. In contrast, human islet amyloid polypeptide (HIP) rats, a non-obese diabetic model with modest hyperglycemia, show preserved behavioral rhythms, photic entrainment, melatonin secretion and molecular clock function [34]. Thus, whether robust hyperglycemia can perturb circadian organization independently of obesity and insulin resistance was unresolved. Our use of the non-obese, non-insulin resistant, insulinopenic, and robustly hyperglycemic *Akita* mouse circumvents these confounders in our study of the impact of diabetic dysmetabolism on circadian clock function *in vivo* and *ex vivo*. By reversal of hyperglycemia in diabetic *Akita* mice, our study identifies glycemia as a main reversible driver of circadian mistiming caused by diabetic dysmetabolism.

The phosphoproteomic analysis nominates PER2 degron regions as glucose-sensitive regulatory sites in the core clock machinery. High glucose increased phosphorylation in both the canonical β-TrCP degron region and the N-terminal degron region, whereas FASP-region phosphorylation was not significantly altered. This pattern is directionally consistent with the shortened free-running period in hyperglycemic *Akita* mice but should be interpreted with caution: the experiments were performed in mPER2 expressing HEK293 cells, and the low FASP-region peptide phosphorylation ratio limits conclusions regarding this region. Since diabetes and hyperglycemia may influence circadian timing through additional nutrient- and hormone-sensitive pathways, including AMPK activation, O-GlcNAcylation and NAD⁺/SIRT1 dependent post-translational clock protein modification, insulin signaling, feeding-related signals, and glucocorticoid action [20, 33, 35–38], phosphosite-specific mutation, PER2 stability assays, and *in vivo* phosphoproteomic analyses in oscillating tissues are required to determine whether PER2 degron phosphorylation mediates the *in vivo* mistiming phenotype.

The liver, a central organ in glucose homeostasis, demonstrated selective clock sensitivity to the diabetic dysmetabolic state relative to lung, a peripheral comparator tissue, consistent with previous PER2::LUC studies showing that one-week high-fat diet preferentially phase-advanced circadian rhythms in liver [31]. We found that damping time in liver explants was sensitive to prior glycemic correction *in vivo*, indicating that glycemia influences the persistence of PER2::LUC oscillations. In tissue explants, damping of the bioluminescence rhythm may reflect changes in cell-autonomous oscillator robustness, progressive desynchronization among cellular clocks, or both [39]. Because explants are removed from *in vivo* glucose, hormonal cues, feeding-related signals and neural input, persistent abnormalities may reflect tissue-intrinsic metabolic imprinting induced by the diabetic state, or altered synchrony among hepatic cellular clocks once systemic timing cues are removed. Thus, hyperglycemia regulates selected aspects of liver clock dynamics, whereas other systemic or tissue-intrinsic features of diabetes contribute to additional hepatic rhythm abnormalities, indicating heterogeneity in clock-perturbing metabolic pathways.

Comparison of the hyperglycemia-associated liver gene expression signature with a liver-specific *Bmal1* disruption signature identified both concordant and discordant genes, indicating that hyperglycemia does not simply phenocopy hepatic *Bmal1* loss. The enrichment of PPAR signaling, PPARE/PPARα motifs, steroid and lipid metabolic pathways, and cytochrome P450-associated genes points to metabolic nuclear receptor signaling as a plausible interface between glycemia and the clock-driven liver transcriptional output. This is in line with findings that 1) nuclear receptors are major rhythmic components of the hepatic circadian transcriptome [26], 2) that PPARα is reciprocally linked with *Bmal1* regulation in rodent liver [40], and 3) that PER2 can interact with nuclear receptors, including PPARα and REV-ERBα, to regulate circadian output genes involved in hepatic metabolism [41]. Accordingly, pharmacological PPARα activation phase-advances circadian behavior and peripheral clock-gene output [42]. Together with the presence of PPARα-regulated genes within the hyperglycemia-*Bmal1* knockout overlap, these findings nominate PPAR-linked nuclear receptor signaling as a candidate axis connecting hyperglycemia, hepatic lipid and steroid metabolism, and clock-associated transcriptional remodeling. Whether PPARα inhibition can reverse the phase advance and period shortening in hyperglycemic *Akita* mice remains to be tested to validate this notion.

Several aspects of the study design strengthen the conclusion that glycemia alters circadian organization. Glycemia was manipulated within the same diabetic model using complementary acute and long-term interventional protocols, allowing reversibility to be tested directly. The interpretation is further supported across experimental contexts, including entrained and free-running behavior, and peripheral tissue oscillatory rhythms. In parallel, *PER2* phosphoproteomics and liver transcriptomics were used to identify plausible molecular and tissue-level correlates of the organismal phenotype. The liver transcriptomic analyses were strengthened by comparison with publicly available *Bmal1* and PPARα datasets, acknowledging that these datasets differed in collection protocols, mouse housing, and experimental design. Our multi-faceted approach strongly supports a glycemia-centered interpretation, while recognizing that fasting and SGLT2 inhibition may also alter nutrient, hormonal, renal, cardiac and systemic physiology beyond lowering glucose in the hyperglycemic *Akita* mice, and that the *in vitro* phosphoproteomic experiment was performed as one biological experiment with technical triplicates.

In conclusion, this study identifies hyperglycemia as a driver of circadian mistiming under diabetic conditions *in vivo* and *ex vivo*. By linking the glycemic state to behavioral phase, endogenous period, liver clock dynamics, *PER2* regulatory phosphorylation, and hepatic nuclear receptor-associated transcription, the study identifies a potential feed-forward axis through which dysglycemia may reinforce circadian disruption. We therefore propose hyperglycemia as a modifiable signal capable of reshaping circadian organization and that glycemic correction may intercept clock disruption in the diabetic state. Considering the adverse consequences of circadian misalignment on insulin sensitivity and secretion, optimization of glycemic control may break a vicious cycle and halt the progressive deterioration of the metabolic state in people living with diabetes via a mechanism beyond known actions of dysmetabolism on the pancreatic β cell, insulin-sensitive tissues, and the vasculature, to include the daily timing and coordination of physiology. The findings therefore raise the possibility that glucose-lowering interventions may influence not only glycemic burden, but also metabolic timing of pathogenic importance. Testing this concept in type 2 diabetes will be important to determine whether improved glycemic control can modify temporal physiology in ways to protect against diabetes progression and its vascular complications, in addition to other co-morbidities linked to circadian disruption, e.g. sleep disturbances, depression, and risk of malignant diseases.

## Materials and methods

### Mouse models

The study used male *Akita* (AK) mice, a hyperglycemic, non-obese, insulinopenic model of diabetes caused by heterozygosity for the *Ins2*^Akita^ mutation (*Ins2*^C96Y^) on a C57BL/6 background, with progressive insulinopenic hyperglycemia developing from approximately 3-4 weeks of age [43, 44]. Male C57BL/6 mice were used as wild-type (WT) controls. Breeding pairs of C57BL/6-*Ins2*^Akita^/J mice were obtained from The Jackson Laboratory (RRID:IMSR_JAX:003548; Bar Harbor, ME, USA). *Akita* and WT mice were crossed with PER2::LUC reporter mice (*B6.129S6-Per2*^tm1Jt^/J; RRID:IMSR_JAX:006852), enabling real-time bioluminescence recording of PER2 rhythms in explanted tissues.

For circadian phenotype effect size reference, h*PER2*-S662G, h*PER2*-WT, and transgene-negative mice previously generated in our laboratory were used as a genetic model of phase-advanced circadian behavior [16].

Mice were maintained under a 12-h light/12-h dark cycle, with Zeitgeber time 0 (ZT0) defined as lights-on and ZT12 as lights-off. Unless otherwise specified, mice had free access to water and irradiated Lab Diet JL Rat and Mouse/Auto 6F 5LG4 regular chow (LabDiet, cat# 0038125, St. Louis, MO, USA). All experimental protocols were conducted according to National Institutes of Health guidelines for animal research and were approved by the Institutional Animal Care and Use Committee at the University of California, San Francisco.

### Fasting and refeeding protocol

For short-term glucose lowering by fasting, food was removed at ZT0. Fasting continued for 24 h, and food was returned. Within each experimental readout, the same mice were assessed under fed and fasted conditions to allow within-individual paired comparisons of fasting effects.

### Empagliflozin treatment

For pharmacologic long-term glucose lowering, *Akita* and control WT mice at 5 weeks of age were randomized to continue regular chow or receive identical chow formulated with empagliflozin (EMPA; Cayman Chemical, cat# 17375, Ann Arbor, MI, USA) at 300 mg/kg diet (Newco Specialty Distributors, Rancho Cucamonga, CA, USA), corresponding to an estimated dose of 60-80 mg/kg body weight/day [19]. EMPA inhibits sodium-glucose cotransporter 2, thereby blocking renal glucose reabsorption, increasing urinary glucose excretion, and lowering blood glucose.

### Biochemical measurements of glucose, HbA1c, and C-peptide

Tail-vein blood glucose concentrations were measured every 2 h from ZT0 to ZT22 during both fed and fasted periods using a CONTOUR NEXT GEN Blood Glucose Monitor (Ascensia Diabetes Care, Parsippany, NJ, USA).

Additionally, trunk blood was collected after isoflurane euthanasia and decapitation into BD Vacutainer K2 EDTA blood collection tubes (BD, cat# 367835, Franklin Lakes, NJ, USA) and kept on ice. Glycated hemoglobin levels in 17-19-week-old mice were measured using the HbA1c kit (Crystal Chem, cat# 80310, Elk Grove Village, IL, USA) in technical quadruplicates. C-peptide I and II levels were measured in plasma from non-fasted mice using a mouse C-peptide ELISA kit (Crystal Chem, cat# 90050, Elk Grove Village, IL, USA) in technical quadruplicates. Blood collected in BD Vacutainer K2 EDTA tubes was centrifuged at 2,000 × *g* for 15 min, and plasma was transferred to fresh microcentrifuge tubes and stored at −80°C for less than 6 months before analysis.

### Video-tracked activity under light-dark conditions

Continuous infrared video-tracking was performed using ANY-maze software (Stoelting Co., Wood Dale, IL, USA; RRID:SCR_014289) to evaluate the phase of behavioral activity under light-dark conditions [45, 46]. Fifteen-week-old mice were entrained to a 12-h light/12-h dark cycle for at least 7 days and acclimatized for at least 2 days in transparent ANY-maze cages before recording. Activity was quantified as time mobile, capturing total detectable movement within the cage, and grouped into 1-h bins.

Under fed conditions, activity was recorded for 4 consecutive days, and for each mouse, each Zeitgeber time bin was averaged across the final 3 recording days. During fasting and refeeding experiments, one 24-h activity cycle was recorded for each feeding state. Activity during ZT10-12, corresponding to the final 2 h before lights-off, was used as the primary analysis window to assess phase-advanced activity under light-dark conditions. Predefined technical outlier exclusion was performed using iterative Grubbs’ testing (α = 0.05) to identify recordings affected by tracking artifacts.

### Wheel-running activity and free-running period

Free-running circadian period was assessed from wheel-running activity recorded in constant darkness. Mice were single-housed in wheel-running cages and monitored using ClockLab software (Actimetrics, Wilmette, IL, USA; RRID:SCR_014309) [45, 47], with free access to food and water. Mice were first entrained to a 12-h light/12-h dark cycle for at least 10 days and then released into constant darkness (DD). Actograms were generated from activity data grouped in 20-min bins. Daily activity onset was detected by ClockLab software, and the free-running period was calculated as the mean interval between consecutive activity onsets. Period analysis began on day 4 of DD to avoid transient cycles after release from light-dark entrainment. Analyses were performed blinded to genotype and treatment.

### Circadian animal body temperature monitoring

Body temperature rhythms were assessed using subcutaneous IPTT-300 temperature transponders (Bio Medic Data Systems, Seaford, DE, USA). Following a previously described protocol [48], transponders were implanted in the interscapular subcutaneous region of WT and *Akita* mice, followed by 1 week of recovery. During recordings, mice were single-housed, and body temperature was measured from outside the cage using a handheld DAS-8007-IUS reader (Bio Medic Data Systems).

Body temperature was recorded in the same mice during separate fed and fasted 24-h light-dark cycles, with 2 days between recording cycles to minimize disturbance from repeated handling. In an initial recording cycle, body temperature was measured every 2 h across the 24-h period. A focused recording was then performed with additional 15-min sampling from ZT8 to ZT14 to capture the anticipatory temperature rise before the rest-to-activity transition. For each mouse, the ZT10-12 body-temperature slope was estimated by linear regression of body temperature values against Zeitgeber time between ZT10 and ZT12.

### PER2 transient transfection and LC-MS/MS analysis

Detailed sample preparation and LC-MS/MS settings are provided in the Supplementary Methods. In brief, human embryonic kidney 293 (HEK293) cells were maintained before transfection in complete Dulbecco’s Modified Eagle Medium (DMEM; Gibco, cat# 41965039; Thermo Fisher Scientific, Waltham, MA, USA) containing 25 mM D-glucose and supplemented with 10% fetal bovine serum (FBS; Gibco, cat# 26140-079) and 1% penicillin-streptomycin (Gibco, cat# 15140-122) at 37°C in a humidified atmosphere with 5% CO_2_.

For transient mPER2 expression, HEK293 cells were transfected with pCMV-Sport2-mPer2 (Addgene plasmid #16204; Watertown, MA, USA) using FuGENE HD transfection reagent (Promega, cat# E2311, Madison, WI, USA). From transfection until lysis 48 h later, cells were cultured in DMEM containing either control glucose (5 mM D-glucose) or high glucose (25 mM D-glucose). Glucose concentrations were prepared using DMEM culture medium (Gibco cat# 11966-025) supplemented with D-glucose (Gibco, cat# A24940-01). Cells were lysed in RIPA buffer (Thermo Fisher Scientific, cat# 89900) supplemented with protease and phosphatase inhibitors (Thermo Fisher Scientific, cat# 87785 and cat# 78420), and protein concentration was determined using the Pierce BCA Protein Assay Kit (Thermo Fisher Scientific, cat# 23235).

For each glucose condition, three technical LC-MS/MS replicates were prepared from one biological experiment. Protein from each replicate was separated by SDS-PAGE, and gel regions corresponding to 150-200 kDa were excised to enrich for mPER2-containing protein bands. Gel pieces were subjected to reduction, alkylation, and in-gel trypsin digestion. Peptides were desalted and dried before LC-MS/MS analysis.

LC-MS/MS was performed on a Bruker timsTOF Pro mass spectrometer (Bruker Daltonics, Bremen, Germany) coupled to a Dionex Ultimate 3000 RSLCnano chromatography system (Thermo Fisher Scientific). Peptides were analyzed in data-dependent acquisition mode. Raw data were processed using FragPipe v20.0 with trypsin specificity allowing up to two missed cleavages. Variable modifications included methionine oxidation and phosphorylation of serine, threonine, and tyrosine; cysteine carbamidomethylation was set as a fixed modification. The precursor false discovery rate was set to 1%, and label-free quantification was performed using MS1 intensity.

Phosphorylation analysis focused on three PER2 regulatory regions: the FASP region containing S659, S662, S665, S668, and S671; the canonical β-TrCP degron region containing S478/S482; and the N-terminal/alternate degron region centered on S93 in mPER2. For each PER2 regulatory region, a phosphorylation ratio was calculated by dividing the summed MS1 intensities of all detected phosphopeptides mapping to that region by the summed MS1 intensities of detected non-phosphorylated peptides spanning the corresponding region. Region-level phosphorylation ratios were compared between cells cultured in 5 and 25 mM glucose.

### PER2::LUC tissue explant bioluminescence

Mice heterozygous for the PER2::LUC reporter allele were euthanized at ZT17-18 under dim red light, and liver and lung explants were rapidly dissected. Explants were placed flat on 0.4-µm membrane inserts (MilliporeSigma, cat# PICM0RG50, Burlington, MA, USA) in 3.5-cm tissue-culture dishes (Greiner Bio-One, cat# 627160, Kremsmünster, Austria) containing 1.2 mL recording medium. Recording medium consisted of phenol red-free high-glucose DMEM containing 25 mM D-glucose (Gibco, cat# 31053028), supplemented with 2% FBS (Gibco, cat# 26140-079), 0.25% penicillin-streptomycin (Corning, cat# 30-002-CI, Corning, NY, USA), 1% HEPES buffer (Corning, cat# 25-060-CI), 2 mM sodium pyruvate (Corning, cat# 25-000-CI), 2 mM glutamine (Thermo Fisher Scientific, cat# 25030-081), and luciferin (beetle luciferin potassium salt; Promega, cat# E1602) at a final concentration of 0.1 mM. Dishes were sealed with vacuum grease and glass coverslips (Thermo Fisher Scientific, cat# 220-38-999) and transferred to an incubated LumiCycle 32 luminometer (Actimetrics, Wilmette, IL, USA) maintained at 37°C and 5% CO_2_. Bioluminescence was recorded every 10 min for 6.5 days.

Traces without detectable circadian oscillations were excluded after blinded evaluation. Bioluminescence data were background-subtracted and analyzed from 2.5 to 6.5 days after culture initiation. Rhythmic parameters were extracted by fitting a damped sine curve after second-order polynomial detrending in LumiCycle Analysis software. Damping time, phase, amplitude, and period were extracted from the fitted rhythms. Damping time was defined as the time required for the fitted rhythm amplitude to decay to 37% of its initial value.

### RNA extraction

Mice were euthanized at ZT11 following a 16-h fast. Liver samples were collected from 18- to 23-week-old male mice, corresponding to mature adult animals, and stored in RNAlater™ Stabilization Solution (Invitrogen, AM7021, Thermo Fisher Scientific) for 1 day at 4°C before transfer to −80°C until RNA extraction.

Total RNA was extracted from 10-30 mg liver tissue using the NucleoSpin RNA kit (Macherey-Nagel, cat# 740955.250, Düren, Germany) according to the manufacturer’s instructions. RNA concentration and purity were assessed using a NanoDrop™ 2000 spectrophotometer (Thermo Fisher Scientific) by measuring absorbance at 230, 260, and 280 nm.

### mRNA sequencing and transcriptomic analyses

Extracted liver RNA was submitted to Novogene GmbH (Planegg, Germany) for RNA quality control, poly(A)-enriched library preparation, and sequencing. Libraries were sequenced on a NovaSeq X Plus platform (Illumina, San Diego, CA, USA) using paired-end 150-bp reads, with a target output of approximately 6 Gb raw data per sample. Sequencing reads were aligned to the mouse reference genome GRCm38/mm10 using STAR. Gene-level counts were assigned to Ensembl gene features using subread, and count matrices were used for downstream differential-expression analysis. Differential expression analysis was performed in *R* using DESeq2. Lowly expressed genes were removed before analysis by requiring a total count >50 across included samples. Variance-stabilized counts were used for principal component analysis as sample-level quality control; no liver samples were excluded after PCA. Differentially expressed genes (DEGs) were defined as genes with Benjamini-Hochberg adjusted *P* < 0.05.

*Akita* and WT liver samples were analyzed separately by comparing untreated and EMPA-treated mice within each genotype. To focus on transcriptional changes linked to glycemic correction rather than genotype-independent effects of EMPA, hyperglycemia-associated DEGs were defined as genes altered by EMPA in *Akita* liver but not in WT liver. This gene set was used for downstream integrative analyses.

Core clock gene-set enrichment was performed using fgseaMultilevel from the fgsea *R* package. Genes were ranked by DESeq2 statistics from the untreated versus EMPA comparison, and enrichment was assessed separately in *Akita* and WT liver. The predefined core clock gene set comprised *Bmal1*, *Clock*, *Npas2*, *Cry1*, *Cry2*, *Per1*, *Per2*, *Per3*, *Nr1d1*, *Nr1d2*, *Rora*, *Rorb*, and *Rorc*. Normalized enrichment scores and nominal *P* values were reported for the displayed enrichment plots.

To compare the hyperglycemia-associated liver transcriptome with transcriptional changes induced by hepatic clock disruption, publicly available raw RNA-seq data from liver-specific *Bmal1* knockout mice (GEO: GSE284601) [24] were reprocessed to generate differential-expression results for liver-specific *Bmal1* knockout versus *Bmal1*^fl/fl^ control liver. Log2 fold-change values from this comparison were matched by gene symbol to the hyperglycemia-associated DEGs and compared with log2 fold-change values from the *Akita* untreated versus EMPA-treated liver comparison. Genes were classified as concordant when both comparisons changed in the same direction and discordant when they changed in opposite directions. Classification required an absolute log_2_ fold change >0.25 in both comparisons; genes below this threshold in either comparison were classified as *other*.

KEGG pathway enrichment was performed using HOMER findGO.pl on gene sets derived from the hyperglycemia-*Bmal1* comparison, using genes detected in our liver RNA-seq dataset as the background. HOMER kegg.txt outputs were parsed in R, and enriched terms were ranked and visualized by -log10 nominal *P* value. Gene-level overlays of selected KEGG pathways, including PPAR signaling and steroid hormone biosynthesis, were generated by highlighting pathway-member genes on the hyperglycemia-*Bmal1* log2 fold-change comparison. These overlays were used to visualize the distribution of pathway genes across concordant, discordant, and *other* gene classes.

To assess whether the hyperglycemia-*Bmal1* transcriptional overlap contained genes responsive to PPARα perturbation, publicly available liver RNA-seq data from whole body *Ppara*-null and control mice were used to define PPARα-responsive genes (GEO SuperSeries: GSE118789) [25]. These genes were then matched by gene symbol to the hyperglycemia-associated DEG set and projected onto the hyperglycemia-*Bmal1* KO comparison to assess whether PPARα-responsive genes were enriched within the concordant or discordant components.

Transcription factor motif enrichment was performed using liver nucleosome-free-region (NFR) ATAC-seq peaks linked to RNA-seq-derived gene sets. For each gene set, all liver NFR peaks annotated to genes in the set were extracted from a public liver ATAC-seq-derived NFR peak atlas [49] (SRA: SRP167062). Motif enrichment was performed using HOMER findMotifsGenome.pl with the GRCm38/mm10 genome, the full liver NFR peak atlas as background, and the -size given option to restrict motif searches to the observed peak boundaries. Known motif enrichment results were visualized from HOMER knownResults.txt, with motifs ranked by HOMER output order and displayed as -log10 nominal *P* value.

### RT-qPCR of core clock genes

Complementary DNA (cDNA) was synthesized from 500 ng total RNA using the iScript™ cDNA Synthesis Kit (Bio-Rad, cat# 1708891BUN, Hercules, CA, USA) according to the manufacturer’s instructions. Gene expression was quantified by RT-qPCR using the QuantStudio™ 5 Real-Time PCR System (Thermo Fisher Scientific, cat# A34322) and SYBR™ Green PCR Master Mix (Applied Biosystems, cat# 4364346, Thermo Fisher Scientific).

Gene-specific primers were designed using NIH Primer-BLAST, Ensembl release 109, or Primer3 version 4.1.0 and purchased from TAG Copenhagen (Copenhagen, Denmark). Primer efficiency and specificity were validated by RT-qPCR and gel electrophoresis, and primer pairs with efficiencies between 90% and 110% were accepted. The following primer pairs were used: *Bmal1* forward, 5′-GTG CCA CTG ACT ACC AAG AAA-3′, reverse, 5′-CCT CCC TTG CAT TCT TGA TCC-3′; *Clock* forward, 5′-AGT CTT GGG AAC ATC AGG CTA-3′, reverse, 5′-GGC CTT TGG TCA GGA ATC TAT-3′; *Cry1* forward, 5′-GCA TCA ACA GGT GGC GAT TT-3′, reverse, 5′-CAT TCC TTG AAA AGC CTG GGA-3′; *Per2* forward, 5′-ACC AGT GGC AAG ATT CAA ACC-3′, reverse, 5′-CCC TGA GCT GTC CCT TTC TAT-3′; *Hprt* forward, 5′-TCC TCA TGG ACT GAT TAT GGA C-3′, reverse, 5′-CCC ATC TCC TTC ATG ACA TCT-3′; and *Ppia* forward, 5′-AGC ACT GGG GAG AAA GGA TT-3′, reverse, 5′-GAT GCC AGG ACC TGT ATG CT-3′.

Reference genes were selected based on expression stability across the four liver groups: *Akita* untreated, *Akita* EMPA, WT untreated, and WT EMPA. Candidate reference genes included *Actb*, *Gapdh*, *Hprt*, *Ppia*, *Rplp0*, and *Ywhaz*. RefFinder [50] was used to identify the most stable reference gene pair, and *Hprt* and *Ppia* showed the greatest stability in both pilot and post hoc analyses. These two genes were therefore used for normalization.

Each RT-qPCR plate included non-template controls for each primer pair and an internal positive control to monitor inter-assay variability. Reactions were prepared in Thermo-Fast 384-well plates (Thermo Fisher Scientific, cat# TF-0384). Ct values were measured in technical triplicates using QuantStudio Design & Analysis Software version 1.6.1 (Thermo Fisher Scientific). Outliers were identified using ROUT with Q = 5% based on normalized expression values and excluded before statistical analysis. For each target gene, ΔCt was calculated as Ct_target_ − Ct_reference_, where Ct_reference_ was defined as the mean Ct of *Hprt* and *Ppia*. Relative expression was calculated using the 2^-ΔΔCt^ method relative to the control group, and values were log_2_-transformed before statistical analysis.

### Quantification and statistical analysis

Data were analyzed and visualized using GraphPad Prism 10 and *R* version 4.5.1. Large language models were used to assist with *R* code drafting and troubleshooting. Statistical tests, sample sizes, replicate definitions, post hoc comparisons, and exclusion criteria are specified in the corresponding figure legends. *P* values <0.05 were considered statistically significant. Significance annotations are shown as follows: ns, not significant; *, *P* < 0.05; **, *P* < 0.01; ***, *P* < 0.001; ****, *P* < 0.0001.

## Acknowledgments

We thank all members of the Ying-Hui Fu and Louis J. Ptáček laboratories and Brian Feldman at the University of California, San Francisco, as well as all members of the Thomas Mandrup-Poulsen and Anniek F. Lubberding groups at the University of Copenhagen, for valuable scientific discussions and support throughout this study.

This work was supported by the National Institute of Neurological Disorders and Stroke (grant R01NS117929 to L.J.P. and grants R35NS132160 and R01NS104782 to Y.-H.F.); the National Heart, Lung, and Blood, Institute (grant K99HL177253 to D.C.L.); the Sandler Program for Breakthrough Biomedical Research, which is partially funded by the Sandler Foundation (to Y.-H.F.); a grant to R.H.R from the Lundbeck Foundation to fund a Danish-American Research Exchange (DARE) stay at the Department of Neurology at the University of California, San Francisco; and by a grant to R.H.R from the Danish Cardiovascular Academy, which is funded by the Novo Nordisk Foundation, grant number NNF17SA0031406 and The Danish Heart Foundation.

## Notes

### Competing Interest Statement

The authors have declared no competing interest.

