## Supplemental Information Appendix for "Glycemia regulates circadian rhythms in behavior and transcriptional output in mice"

Thomas Mandrup-Poulsen, tmpo@sund.ku.dk

Louis J. Ptáček, louis.ptacek@ucsf.edu


**This PDF file includes:**

Figs. S1 to S4

SI Materials and Methods

SI References

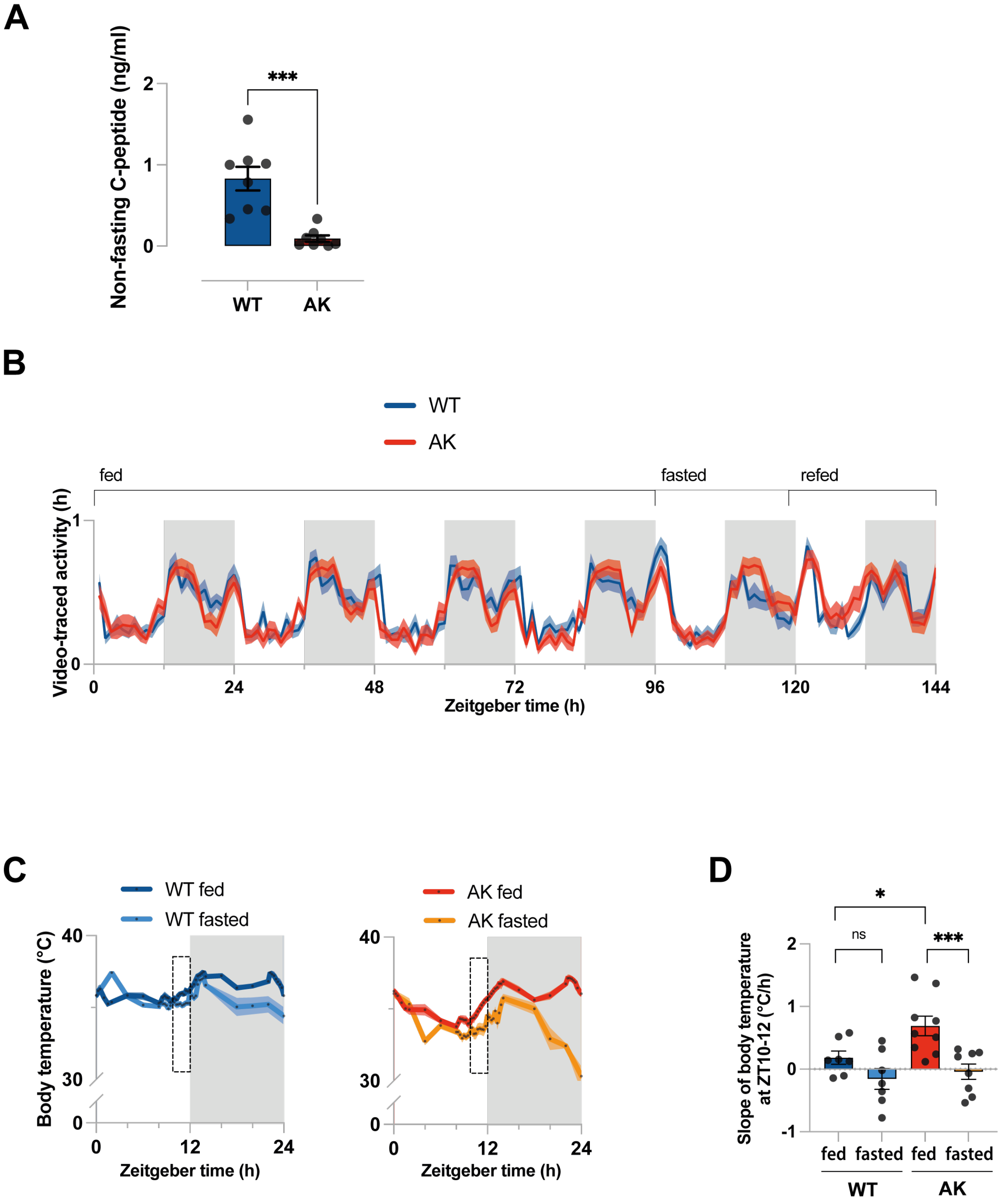


**Figure S1: Diabetic Akita mice are insulinopenic and show fasting-sensitive phase-advanced behavioral outputs.**

**A,** Non-fasting plasma C-peptide concentrations in WT and diabetic *Akita* (AK) mice. WT, n = 8; AK, n = 8.

**B,** Continuous video-tracked locomotor activity in WT and AK mice across fed, fasted, and refed light-dark cycles. Food was removed at ZT96, corresponding to lights-on, and returned 24 h later. The fasted interval corresponds to the recordings summarized in Figure 1C,D; the fed interval shows the four preceding baseline days, and the refed interval shows the 24-h interval after food return. WT, $n = 16$; AK, $n = 14$; one WT fed recording and one WT refed recording are unavailable owing to technical video-tracking failure.

**C,** Body-temperature profiles across the light-dark cycle in WT and AK mice under fed and fasted conditions.

**D,** Quantification of the body-temperature slope (temperature change/h) during ZT10-12, corresponding to the interval before lights-off. One body-temperature slope value was excluded using ROUT with $Q = 1\%$.

Data are presented as mean ± SEM. Statistical significance was assessed by unpaired two-sided t-test for C-peptide concentrations (**A**) and by mixed-effects model with genotype and feeding condition as factors, followed by uncorrected Fisher’s least significant difference test for body-temperature slope (**D**). ns, not significant; $*P < 0.05$; $***P < 0.001$.

**MS spectra for PER2 residues 81-111**

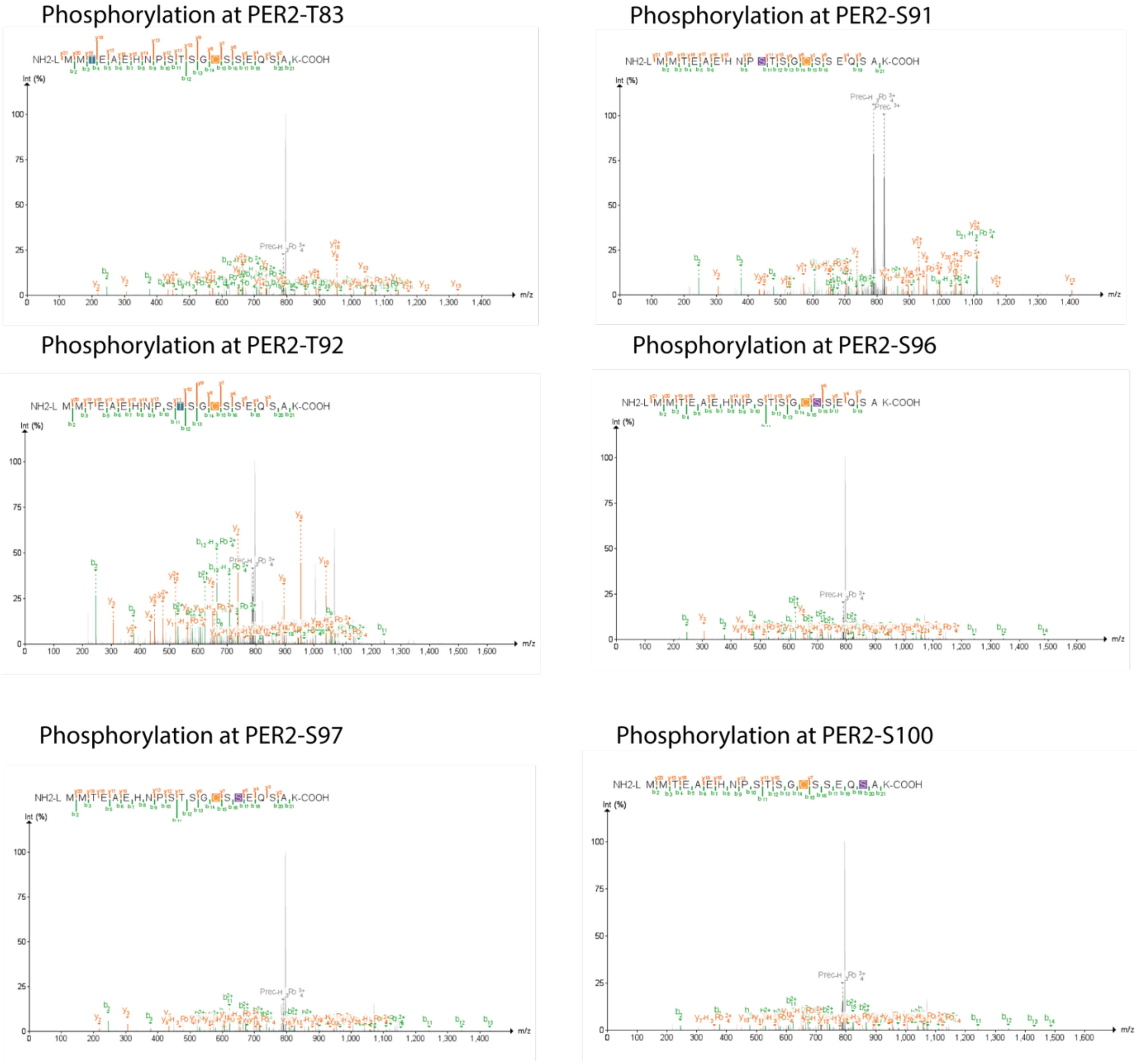



**Figure S2: Additional phosphorylation events detected within the N-terminal region of mPER2.**

Representative annotated LC-MS/MS spectra of mPER2 phosphopeptides mapping to amino acid residues 81-111 in HEK293 cells transiently expressing mPER2 after 48 h culture in 5 or 25 mM glucose. Spectra show phosphorylation at PER2-T83, PER2-S91, PER2-T92, PER2-S96, PER2-S97, and PER2-S100. The peptide sequence above each spectrum shows the detected phosphopeptide, with the highlighted serine (S) or threonine (T) indicating the assigned phosphorylation site and highlighted cysteine (C) indicating carbamidomethylation site. Assigned b- and y-ions are shown in green and orange, respectively. Int (%), relative fragment-ion intensity normalized to the base peak; m/z, mass-to-charge ratio; -$H_3PO_4$, neutral loss of phosphoric acid; Prec., precursor ion.

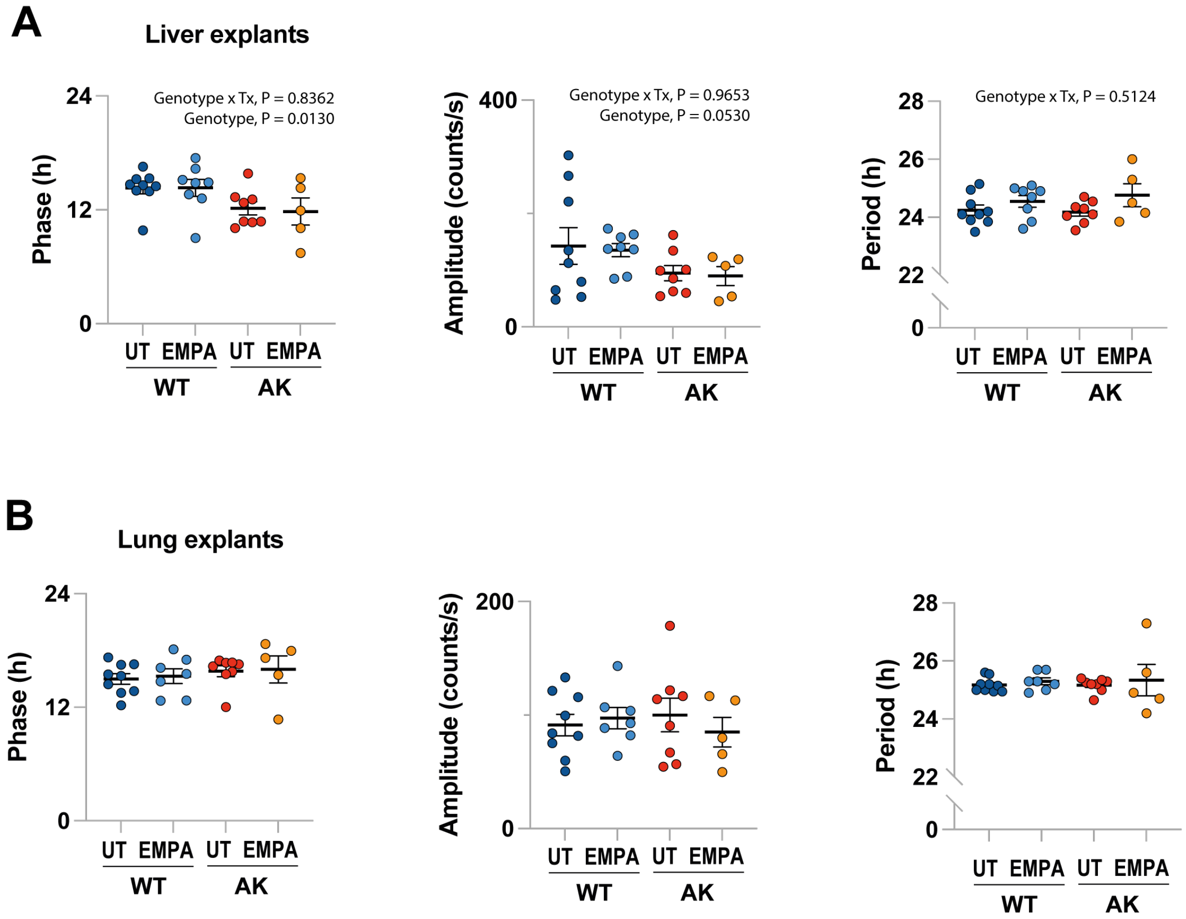


**Figure S3: Liver but not lung PER2::LUC rhythmic parameters are altered in diabetic *Akita* mice.**

**A,** Quantification of phase, amplitude, and period in PER2::LUC liver explants from untreated (UT) and empagliflozin-treated (EMPA) WT and diabetic *Akita* (AK) mice.

**B,** Quantification of phase, amplitude, and period in PER2::LUC lung explants from UT and EMPA-treated WT and AK mice. Explants were collected at ZT17-18 and recorded *ex vivo* for 6.5 days in medium containing 25 mM glucose. Rhythmic parameters were extracted from days 2.5-6.5 after culture initiation. Data are presented as mean ± SEM. For liver explants, WT UT, n = 9; WT EMPA, n = 8; AK UT, n = 8; AK EMPA, n = 5. For lung explants, WT UT, n = 9; WT EMPA, n = 7; AK UT, n = 8; AK EMPA, n = 5. Statistical significance was assessed by two-way ANOVA, followed by Šídák’s multiple comparisons test. ns, not significant.

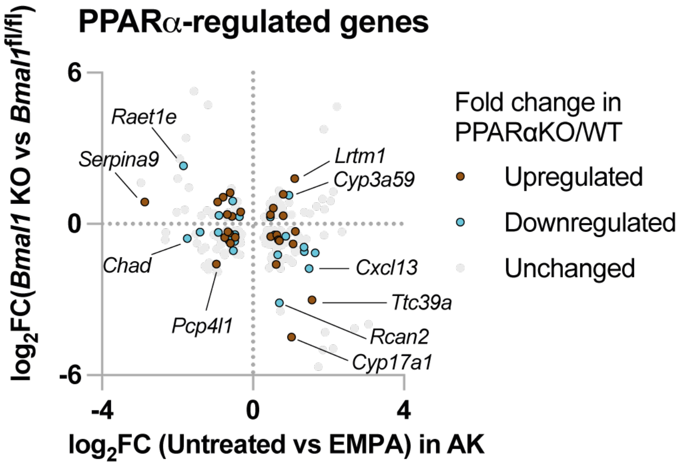


**Figure S4: PPARα-regulated genes map to the hyperglycemia–*Bmal1* knockout comparison.**

Projection of PPARα-regulated genes, derived from publicly available liver RNA-seq data from PPARα knockout and control mice (GEO: GSE118789), onto the hyperglycemia-*Bmal1* knockout comparison. Points indicate hyperglycemia-associated genes and are colored by direction of regulation in PPARα knockout versus WT liver. Selected genes are annotated.

DEGs were identified using DESeq2 with Benjamini-Hochberg-adjusted $P < 0.05$.

### Supplementary Methods

#### In-gel digestion and peptide cleanup

Human embryonic kidney 293 (HEK293) cells were transiently transfected with the pCMV-Sport2-m*Per2* (Addgene plasmid #16204; RRID:Addgene_16204; Watertown, MA, USA) vector using FuGENE HD transfection reagent (Promega, cat# E2311, Madison, WI, USA) according to the manufacturer’s protocol. From transfection until lysis 48 h later, cells were cultured in DMEM containing either 5 or 25 mM D-glucose, prepared using DMEM culture medium (Gibco, cat# 11966-025) supplemented with D-glucose (Gibco, cat# A24940-01). Cells were lysed in RIPA buffer (Thermo Fisher Scientific 89900) with protease and phosphatase inhibitors (Thermo Fisher Scientific 87785 and 78420). After sonication, supernatants were stored at -80°C. Protein quantification was performed using Pierce™ BCA protein assay kit according to the manufacturer’s protocol in a SpectraMax i3x multimode microplate reader (Molecular Devices).

For SDS-PAGE, lysates were mixed with RIPA buffer (Thermo Fisher Scientific 89900) and NuPAGE™ sample buffer (Thermo Fisher Scientific NP007), 10% β-mercaptoethanol, protease (Thermo Fisher Scientific 87785) and phosphatase (Thermo Fisher Scientific 78420) inhibitor cocktails with a final concentration of 70 µg protein per sample. Sodium dodecyl sulfate-polyacrylamide gel electrophoresis (SDS-PAGE) was performed using NuPAGE™ Tris-acetate SDS Running Buffer (Thermo Fisher Scientific LA004) and NuPAGE™ 3-8% Tris Acetate gels (Thermo Fisher Scientific EA037PK2) placed on ice. The gels were submerged in a solution containing 50% methanol and 10% acetic acid. Silver staining was performed using sequential incubations in 50% methanol, sodium thiosulfate (Sigma, 27263-250G), silver nitrate (Sigma, 209139-100G), and developer solution containing sodium carbonate (Sigma, S7795-500G), 4% formaldehyde, sodium thiosulfate, and EDTA (Sigma, E5391-250G).

One gel piece per lane, covering the 150 to 200 kDa molecular weight range, was excised, and destained by washing with 100 mM ammonium bicarbonate (Fluka 40867-50G), then in 100% acetonitrile (ACN), and 10 mM DTT in 100 mM ammonium bicarbonate before incubation at 56 °C. Subsequently, 55 mM iodoacetamide was added and samples were incubated in the dark. The gels were washed with a 50% ACN solution and finally with a 100% ACN solution. Trypsin (Promega V5111) 12.5 ng/µL in 100 mM ammonium bicarbonate was added to cover the gel pieces for 2 h on ice and then overnight at 37 °C. Supernatants were collected, and peptides were purified using C18 StageTips, as described by Rappsilber et al. [1].

The samples were acidified with 10% trifluoroacetic acid (TFA) to pH < 2 and loaded onto 200 µL StageTips containing two C18 filter discs. StageTips were conditioned with 100% methanol, equilibrated with 80% acetonitrile (ACN), and washed with 0.1% TFA by centrifugation at 1,200 x g. Approximately 20 µg of trypsin-digested protein was loaded onto each StageTip, centrifuged at 1,200 x g, and washed with 0.1% TFA. StageTips were transferred to fresh LoBind tubes, and peptides were eluted by centrifugation with 80% ACN and 0.1% formic acid (FA). ACN was removed using a SpeedVac centrifuge at 30°C. Dried peptides were reconstituted in 0.1% FA and loaded into glass vials with inserts.

#### LC-MS/MS acquisition and database search

Mass spectrometry (MS) analyses were performed using a Bruker timsTOF Pro mass spectrometer (Bruker Daltonics) in positive ion mode with a Captivespray ion source connected online to a Dionex Ultimate 3000RSnano chromatography system (Thermo Fisher Scientific) equipped with dual reversed phase trap columns (Nano Trap RP-2; Phenomenex). Peptide separation was achieved using a 15 cm Aurora column (Ion Opticks) at 45°C, using a solvent gradient of 28 min for data-dependent acquisition (DDA) with acetonitrile containing 0.1% formic acid as the eluent. The mass spectrometer was operated with a cycle time of 1.1 s and a TIMS ramp time of 100 ms. The MS scan range was set to 100-1700 m/z. Database searches of DDA data against a sequence library containing the human proteome spiked with mPER2 (uniprot accession O54943) was performed using FragPipe v20.0 with the following parameters: enzyme – trypsin with two missed cleavages; variable modifications - oxidation (+15.99 Da) of methionine, phosphorylation (+79.97 Da) of serine, threonine, and tyrosine; fixed modification - cysteine carbamidomethylation (+57.0214 Da); MS1 accuracy ±20 ppm, precursor false discovery rate (FDR) 1%, and label-free quantification (LFQ).

Match between runs (MBR) was enabled in FragPipe to improve consistency of peptide identification and quantification across LC-MS/MS runs. We focused on three PER2 regulatory regions: the FASP region (S659, S662, S665, S668, and S671), the canonical degron region (S478/S482), and the alternate degron region (S93) in mPER2 [2]. MS/MS spectra of peptides mapping to these regions were evaluated to identify phosphorylation sites.

For each PER2 regulatory region, a phosphorylation ratio was calculated by dividing the summed MS1 intensities [3] of all detected phosphopeptides mapping to that region by the summed MS1 intensities of detected non-phosphorylated peptides spanning the corresponding region.
